# Prediction of Tendinopathy in Patients with Obesity from Electronic Health Records Using a Bi-Positional Embedding Transformer Encoder

**DOI:** 10.64898/2026.12.10.773014

**Authors:** Tianyi Zhang, Jiusi Wang, Kevin Wang, Daniel Lee, Ruihan Huang, Mingqiang Ren, LiRong Wang

## Abstract

Deep learning models trained on electronic health records (EHRs) could help anticipate disease before it is diagnosed, but their reported performance depends on how cases and controls are selected, and what they learn is difficult to interpret. Obesity is associated with a higher risk of tendinopathy, which is usually recognized only after symptoms limit function. We applied the Bi-Positional Embedding Transformer Encoder (BiPETE), which encodes the time between visits with rotary positional embeddings (RoPE) and the order of visits with sinusoidal positional embeddings (SPE), to predict tendinopathy before its first recorded diagnosis in patients with obesity.

Using de-identified EHR data from UPMC, a health system in western Pennsylvania, we constructed a cohort of 18,688 patients with obesity and no recorded prior tendinopathy, in which each control shared the calendar date of prediction with its matched case, 15 days before the case’s first tendinopathy diagnosis. Each one-year history was represented as a sequence of diagnosis, procedure, medication, abnormal laboratory, and emergency visit codes, together with age, sex, body mass index, and race. Trained without pretraining, BiPETE achieved an area under the receiver operating characteristic curve (AUROC) of 71% under five-fold cross-validation, and a logistic regression with tuned regularization performed at least as well. Self-attention and the embedding of visit order contributed to this performance, whereas the encoding of days between visits did not. Matching on the calendar date removed a difference that, in an earlier unmatched design, allowed the index year alone to separate cases from controls better than any model. Integrated Gradients attributed higher predicted risk mainly to earlier musculoskeletal conditions and their diagnostic work-up, and the sign of the mean attribution of each code agreed with the effect of removing that code from patient records for 86% of the codes tested. In an obesity cohort from the All of Us Research Program, BiPETE reached an AUROC of 77%.

These results suggest that BiPETE could be applied to a new outcome and health system without large-scale pretraining, and that a cohort matched on calendar time, together with signed attribution summaries checked against masking, may provide a basis for evaluating EHR-based models of tendinopathy risk in further data sources and for identifying patients for earlier intervention.

## 1 Introduction

Tendinopathy, a clinical syndrome of tendon pain, swelling, and impaired function, is a common cause of chronic musculoskeletal disability and frequently affects the rotator cuff, Achilles, patellar, and gluteal tendons [1, 2]. Obesity affected nearly 40% of adults in the United States in 2015–2016, and its prevalence increased from 2007–2008 to 2015–2016 [3]. Obesity has also been consistently associated with a higher risk of tendinopathy, tendon tear, and tendon rupture [4, 5, 6]. Excess body mass increases the mechanical load on weight-bearing tendons, while adipose-derived inflammatory mediators, insulin resistance, and dyslipidemia alter the tendon matrix and impair repair [5, 7]. Medications also contribute to tendon injury, as fluoroquinolone antibiotics and systemic corticosteroids have been linked to tendon rupture [8]. Because tendinopathy develops gradually and is often diagnosed after symptoms have become persistent, identifying patients with obesity who are at high risk could allow earlier preventive measures such as weight management, activity modification, and review of medications associated with tendon injury.

Electronic health records (EHRs) document diagnoses, medications, laboratory results, and encounters over time, and deep learning models trained on EHR data have achieved strong performance in predicting clinical outcomes [9, 10]. A central difficulty in this setting is temporal modeling, since visits occur at irregular and often sparse intervals that differ widely across patients [11]. Early models such as RETAIN represented visit sequences with recurrent networks and attention [12], and transformer architectures [13] have since been widely adopted. BEHRT [14] and Med-BERT [15] pretrain bidirectional transformer encoders on large EHR corpora and represent time with learned positional embeddings for visits and age, and TransformEHR adds sinusoidal embeddings derived from visit dates [16]. These methods rely on absolute positional encodings, which leave the learning of relative time dependencies to the attention layers, and on large-scale pretraining that many single-outcome studies cannot perform.

BiPETE was proposed to address these limitations for the prediction of alcohol and substance use disorders (ASUD) in patients with depression or post-traumatic stress disorder [17]. It encodes the number of days between visits with rotary positional embeddings (RoPE), which rotate the query and key vectors of each token by an angle determined by its position, so that attention between two codes depends on the time separating their visits [18]. Because visit gaps vary widely across patients, BiPETE also encodes visit order with sinusoidal positional embeddings (SPE) [13], which assign the same absolute position to all codes from one visit and keep the ordering signal stable when intervals are irregular. The model was trained from random initialization on a single prediction task, and its predictions were interpreted with Integrated Gradients [19]. On All of Us data, BiPETE achieved an area under the receiver operating characteristic curve (AUROC) above 96% in the depression and post-traumatic stress disorder cohorts, and in the depression cohort it outperformed versions that used only RoPE or only SPE [17]. The generalizability of this design to other clinical domains, data sources, and outcomes has not yet been evaluated.

Applying such a model to a new outcome also depends on how the cohort is constructed and on whether its predictions can be interpreted. In EHR case-control studies, the observation windows of cases are often anchored to the diagnosis date while those of controls are anchored to a different reference point, and this difference can introduce a temporal bias that inflates the apparent performance of prediction models [20]. In addition, a risk prediction is more likely to be used in clinical practice when clinicians can see which features drive it, and explainability is therefore considered a key requirement for deep learning models in healthcare [21, 22].

In this study, we applied BiPETE to predict tendinopathy in patients with obesity 15 days before its first recorded diagnosis, using EHR data from UPMC (the University of Pittsburgh Medical Center), a multi-hospital health system centered in western Pennsylvania, to examine whether the bi-positional design transfers from the original psychiatric cohorts to a musculoskeletal outcome and a health-system data source. We represented each patient’s history with an input that combines diagnosis categories, procedure codes, medications, abnormal laboratory results, and emergency visits, together with age, sex, body mass index (BMI), and race. To remove calendar-time differences between cases and controls, we constructed a risk-set matched cohort in which each control shares the index date of its case, and we compared it with an unmatched design to show how such differences affect model predictions. To quantify the contributions of RoPE and SPE in this setting, we compared BiPETE with ablated variants and baseline models on identical cross-validation folds. We also estimated the associations of age, sex, BMI, smoking status, and alcohol use with case status. We then applied Integrated Gradients [19] to identify diagnoses, procedures, medications, and laboratory abnormalities associated with higher or lower predicted tendinopathy risk, and we checked these attributions against the effect of removing each code from patient records. Finally, to examine whether the findings extend to another data source, we applied the same pipeline to data from the All of Us Research Program [23].

## 2 Methods

### 2.1 Data source and cohort definition

We used de-identified structured EHR data from UPMC obtained through the University of Pittsburgh Health Record Research Request (R3) service. The University of Pittsburgh Institutional Review Board determined that this study, which used only de-identified data, does not constitute human subjects research (STUDY19020153). The extract contained demographics, vital signs, diagnoses, procedures, medication orders and pharmacy fills, laboratory measurements, and encounter records for 100,000 randomly selected patients with obesity (BMI of at least 27 kg/m²), delivered in March 2022 as four cohort files that we merged before preprocessing. Tobacco and alcohol histories were delivered in a supplementary extract in July 2022. The data were stored and analyzed within the secure computing environment of the University of Pittsburgh Center for Research Computing.

Tendinopathy cases were defined by a first recorded diagnosis in the International Classification of Diseases, Tenth Revision, Clinical Modification (ICD-10-CM) in the categories M75 (shoulder lesions), M76 (enthesopathies of the lower limb, excluding foot), or M77 (other enthesopathies), including all subcodes (Supplementary Table 1). Code-based definitions of tendinopathy have been used in large health record studies in the ICD-10-CM era [24]. We did not include synovitis and tenosynovitis (M65), which some definitions include [24], because tenosynovitis primarily involves inflammation of the tendon sheath and is considered clinically distinct from tendinopathy [25]. Category M66 (spontaneous rupture of synovium and tendon) was not included because it describes an acute rupture, which is clinically distinct from tendinopathy, and patients whose only tendon-related code was M66 remained eligible as controls.

In the clinical scenario we modeled, a patient with obesity and no prior diagnosis of tendinopathy presents at a clinic, and the risk of new-onset tendinopathy is assessed from the patient’s records over the preceding year. For each case, the diagnosis date T was the date of the first M75–M77 code, and the index date was set 15 days earlier. Predictors were extracted from the 365 days before the index date (Figure 1). The 15-day gap excludes the visit at which tendinopathy was diagnosed and the days immediately before it, and because visits in the preceding weeks may already include the diagnostic work-up for tendon symptoms, we also evaluated a 30-day gap as a sensitivity analysis (Section 2.6).

**Figure 1.**
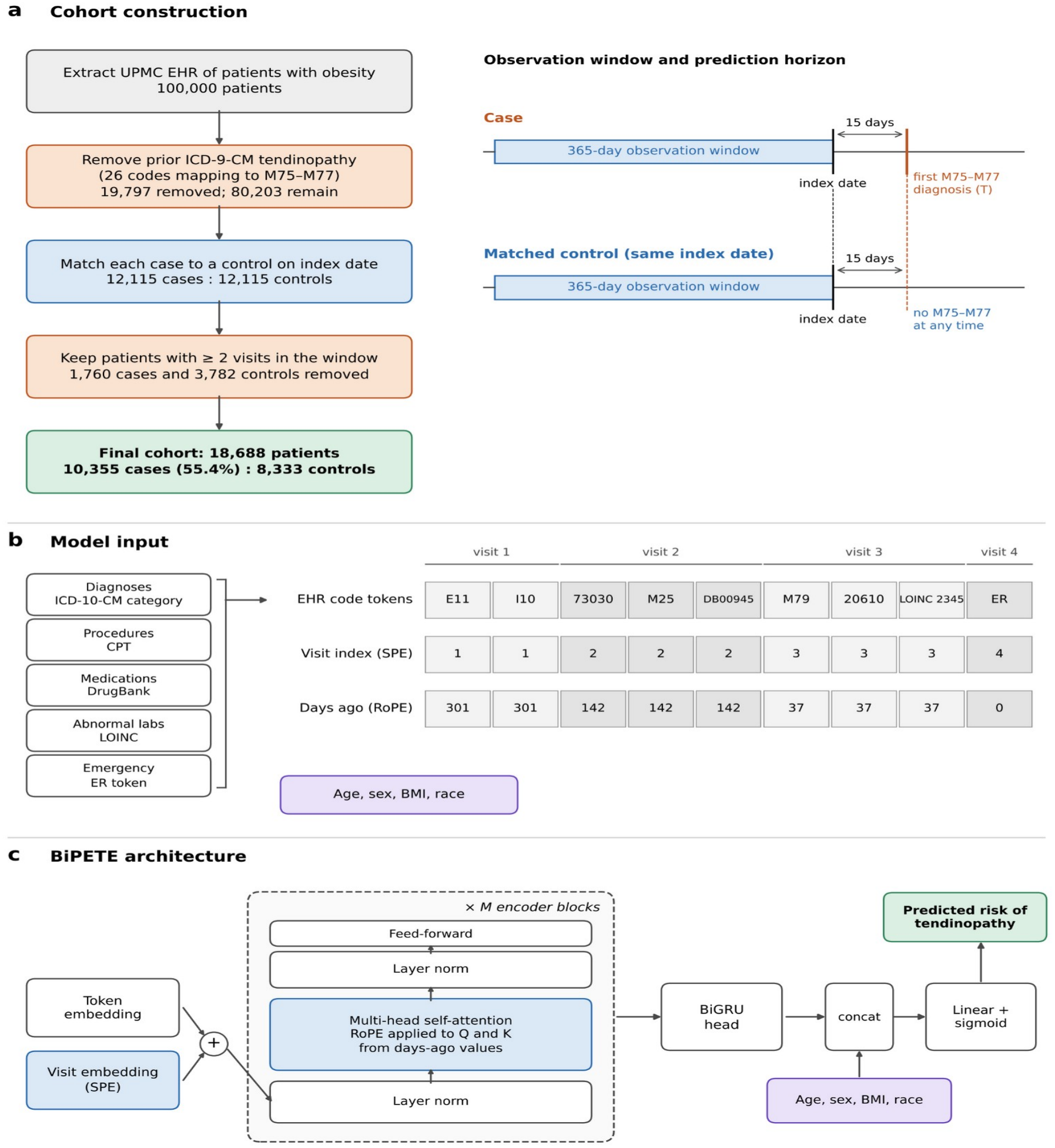
Cohort construction, model input construction, and the BiPETE architecture. (a) Cohort construction with the ICD-9-CM exclusion, risk-set matching, and the two-visit requirement. For each case, EHR codes are extracted from the 365-day observation window ending at the index date, 15 days before the first tendinopathy diagnosis, and the matched control uses the same index date. Index dates were restricted to dates after June 30, 2016. (b) Each patient is represented by three aligned sequences of code tokens, visit indices, and days-ago values; repeated values in the visit and days-ago sequences indicate codes recorded during the same visit, and the codes shown are illustrative. Sequences longer than 512 tokens are truncated. Age, sex, BMI, and race are a separate input that enters the model at the classifier head. (c) Token and visit embeddings are summed and passed through M encoder blocks (M = 3 in the main model) with RoPE applied to the query (Q) and key (K) projections, and the BiGRU output is concatenated with age, sex, BMI, and race before the output layer.

Because coding with the Ninth Revision (ICD-9-CM) ended in October 2015 and all index dates fall after that transition (the earliest index dates in the final cohort fall in 2016), any ICD-9-CM tendinopathy code in a patient’s record precedes the index date. We therefore excluded all patients with an ICD-9-CM code that maps to M75–M77, so that cases represent first-ever (incident) tendinopathy diagnoses and controls have no recorded tendinopathy history. The 26 qualifying codes (726.x and 727.61; Supplementary Table 1) were identified as every ICD-9-CM code with at least one mapping to M75–M77 in the ICD-9-CM to ICD-10-CM crosswalk used for diagnosis grouping in the preprocessing pipeline, an approach used to translate code-based phenotype definitions between the two coding systems [26]. The exclusion was based on each patient’s entire record and removed 19,797 patients, most often for rotator cuff syndrome (726.10), enthesopathy of the hip region (726.5), other affections of the shoulder region (726.2), lateral epicondylitis (726.32), and adhesive capsulitis of the shoulder (726.0).

Controls were selected by risk-set matching [27], so that each control shares the index date of its matched case. At the index date of a case, a patient was eligible as a control if the patient had no M75–M77 diagnosis at any time in the record, had a recorded encounter on or after T so that the patient was observed to remain free of tendinopathy through that date, had a first recorded BMI of at least 27 kg/m² on or before the index date, and had at least 365 days between the first recorded encounter and the index date. The history and BMI requirements also applied to cases. Index dates were restricted to dates after June 30, 2016. For each case, the first eligible control in the order of the data extract was selected, and each control was used at most once, which matched 12,115 cases to 12,115 distinct controls. The matched control received the index date of its case, so both members of a matched pair share the same calendar date and observation window.

After the ICD-9-CM exclusion and matching, patients with fewer than two visits in the observation window were removed. This step removed 1,760 of the 12,115 matched cases and 3,782 of the 12,115 matched controls and left the other members of those pairs unpaired. The final cohort included 18,688 patients, of whom 10,355 (55.4%) were cases and 8,333 were controls (Table 1 and Supplementary Table 2). This near-balanced ratio differs from the natural case prevalence used in the original BiPETE cohorts [17].

**Table 1.** Characteristics of the UPMC and All of Us cohorts after preprocessing.

| Statistic | UPMC cohort | All of Us cohort |
|---|---|---|
| Patients | 18,688 | 58,231 |
| Cases : controls | 10,355 : 8,333 | 33,594 : 24,637 |
| Excluded for prior ICD-9-CM tendinopathy codes | 19,797 | 39,528 |
| Age, median (IQR), years | 63 (52–72) | 58 (46–67) |
| Age < 45 / 45–64 / ≥ 65 years, n (% cases) | 2,712 (50.2) / 7,545 (58.8) / 8,431 (54.1) | 13,059 (43.1) / 26,077 (62.8) / 19,105 (60.6) |
| Female sex, n (%) | 11,238 (60.1) | 37,662 (64.7) |
| Race, White / Black / other or unknown, n (%) | 16,402 (87.8) / 2,123 (11.4) / 163 (0.9) | 33,981 (58.4) / 10,764 (18.5) / 13,486 (23.2) |
| Race, White / Black / other or unknown, % (cases; controls) | 86.2 / 12.6 / 1.2; 89.8 / 9.8 / 0.5 | 61.1 / 17.7 / 21.1; 54.6 / 19.4 / 26.0 |
| BMI, median, kg/m<sup>2</sup> | 34.6 | 31.1 |
| Smoking status before the index date, current / former / never, % (cases; controls) | 10.2 / 38.5 / 51.3; 11.3 / 38.4 / 50.2 | 10.8 / 30.9 / 58.3; 14.0 / 27.3 / 58.7 |
| Alcohol history documented before the index date, % (cases; controls) | 32.2; 28.1 | 89.7; 93.3 |
| Vocabulary size (diagnosis / procedure / medication / laboratory / ER) | 1,834 / 456 / 1,067 / 261 / 1 | 1,592 / 246 / 1,611 / 1,366 / 0 |
| Token frequency share (diagnosis / procedure / medication / laboratory / ER) | 47.2% / 24.1% / 13.6% / 14.7% / 0.5% | 47.4% / 3.7% / 20.6% / 28.2% / 0.0% |
| Visits per patient, median (IQR) | 10 (6–18) | 9 (5–13) |
| Tokens per patient, median (IQR) | 70 (41–127) | 46 (22–93) |
| Patients with at least one medication token | 18,155 (97.1%) | 42,954 (73.8%) |

### 2.2 EHR preprocessing

To represent the clinical context of each patient, we constructed input sequences from five types of events recorded in the observation window. Diagnosis codes were grouped into three-character ICD-10-CM categories, with ICD-9-CM codes mapped to the corresponding categories through the crosswalk described in Section 2.1, and each category served as one token. Procedures were represented by Current Procedural Terminology (CPT) codes and restricted to the 568 codes recorded in at least 100 encounters in the extract, of which 456 occurred in the observation windows of the final cohort. Medication orders and pharmacy fills from all four cohort files were mapped to DrugBank identifiers [28] by matching their generic drug names to the DrugBank vocabulary. Laboratory results were represented by Logical Observation Identifiers Names and Codes (LOINC) [29] and restricted to results flagged as abnormal (high or low) for laboratory components that occurred at least 100 times in the cohort, with high and low results of the same component sharing one token. Each emergency department encounter added one ER token to the corresponding visit as an indicator of acute events. Each encounter defined a visit, and encounters that overlapped in time were merged into a single visit.

In addition to the code sequences, we extracted age, sex, BMI, and race (White or other race) for each patient, with age computed at the index date. In the main model, BMI was taken from the measurement closest to the index date, which for some patients came from a visit after the index date. BMI values above 80 kg/m², recorded for 15 patients, were treated as data-entry errors and capped at 80. For a sensitivity analysis, we replaced BMI with the latest measurement on or before the index date and added smoking status and alcohol use from the tobacco and alcohol history files, again using the latest record on or before the index date. Smoking status was classified as never (including passive exposure), former, or current, and alcohol use was classified as none, 1 to 7 drinks per week, more than 7 drinks per week, or not recorded, with drinks summed over drink types recorded on the same date. Smoking status was available for all patients, whereas alcohol use was recorded before the index date for about 30% of patients (32.2% of cases and 28.1% of controls).

### 2.3 Input representation

Following BiPETE [17], each patient was converted into three aligned sequences of equal length (Figure 1). The first is the sequence of EHR code tokens ordered by visit. The second is the visit-index sequence, which assigns the chronological visit number, starting at 1 for the earliest visit, to every code recorded in that visit. The third is the days-ago sequence, which gives the number of days between each visit and the patient’s last visit in the observation window, with codes from the last visit assigned a value of 0 and a maximum of 364. Visit indices are encoded with SPE [13] and are referred to as visit embeddings, and days-ago indices are encoded with RoPE [18] and are referred to as days-ago embeddings. Sequences longer than 512 tokens were truncated by removing the earliest tokens, which affected 213 patients (1.1%).

Because all codes in a visit share one days-ago value, RoPE applies the same rotation to them, and attention between codes from different visits depends on the number of days separating those visits [18]. SPE adds the same absolute visit-order vector to all codes in a visit, which reinforces visit grouping and provides an ordering signal that is independent of the length of the gaps between visits.

### 2.4 BiPETE architecture

We used the BiPETE architecture as described in the original study [17]. BiPETE adapts the bidirectional transformer encoder of BERT [30] for classification without pretraining, and all parameters are randomly initialized. The token embeddings of EHR codes are summed with the visit embeddings and passed through a stack of encoder blocks. Each block uses a pre-layer normalization configuration [31], multi-head self-attention with RoPE applied to the query and key projections, a fully connected feed-forward layer, and residual connections. A bidirectional gated recurrent unit (BiGRU) [32, 33] head processes the encoder output and produces a single logit, which is passed through a sigmoid function and optimized with binary cross-entropy loss against the tendinopathy label.

In the main model, age, sex, BMI, and a binary race indicator (White or other race) are concatenated with the final hidden state of the BiGRU head before the output layer, with age divided by 100. In the sensitivity analysis, the smoking and alcohol indicators were added to these patient-level inputs at the same position. The version of BiPETE without patient-level inputs, referred to as the code-only BiPETE, served as the base for the ablation variants (Section 2.6).

The encoder uses three blocks, nine attention heads, and an embedding dimension of 576, for a total of approximately 35.5 million parameters (35.47 to 35.52 million across folds, depending on the vocabulary of each training set). The BiGRU head has two recurrent layers with a hidden dimension of 512. In the original implementation, which we kept unchanged, the classifier uses the final forward and backward states of the first layer, so only the first layer contributes to the output.

Models were implemented in PyTorch [34] and trained with the AdamW optimizer (β₁ = 0.9, β₂ = 0.999, weight decay 0.03), a peak learning rate of 0.0008 with linear warm-up over the first 500 steps followed by linear decay, a batch size of 64, dropout of 0.3, and gradient clipping at 1.0 on NVIDIA A100 GPUs provided by the University of Pittsburgh Center for Research Computing.

### 2.5 Model training and evaluation

We evaluated all models with five-fold cross-validation [35]. Patients were assigned to five folds stratified by case status with StratifiedKFold in scikit-learn [36] and a fixed random seed. In each iteration, one fold served as the test set and the remaining patients were split into training and validation sets, giving an overall training, validation, and test ratio of 7:1:2, and each patient appeared in exactly one test set. Models were trained for up to 30 epochs, and the checkpoint with the highest validation AUROC in each fold was evaluated on the corresponding test set. All models in a comparison used the same folds, and all runs used the same random seed and deterministic computation settings.

We report AUROC and the area under the precision-recall curve (AUPRC) as the primary evaluation metrics. Both metrics summarize performance across all decision thresholds; AUROC reflects the trade-off between the true-positive and false-positive rates, and AUPRC reflects the trade-off between precision and recall [37]. Because cases make up 55.4% of our cohort, the AUPRC of a random classifier is approximately 0.55, so AUPRC values are not directly comparable with those of the original BiPETE cohorts, in which this baseline was approximately 0.2 to 0.25 [17]. We also report the Brier score, the mean squared difference between predicted probabilities and outcomes, as a measure of the accuracy of predicted probabilities, and positive predictive value (PPV), sensitivity, and specificity at a decision threshold of 0.5. All metrics are reported as the mean and standard deviation across the five held-out test folds.

To test whether matching removed the calendar-time difference between the groups, we ranked patients by their index year alone and computed the AUROC of this ranking, referred to as the year-only AUROC, in the final 15-day cohort, the 30-day matched cohort, and the earlier unmatched cohort. An AUROC near 0.5 indicates that calendar time alone does not separate cases from controls, whereas a value far from 0.5 in either direction indicates that it does.

### 2.6 Baselines, ablations, sensitivity analyses, and patient characteristics

We compared BiPETE with logistic regression (LR), Bernoulli naive Bayes (BNB), and a BiGRU without the transformer encoder. LR was included to measure how well a linear model of code presence predicts tendinopathy, and BNB was included to assess whether the presence or absence of codes predicts tendinopathy under the assumption of conditional independence among codes. Both were trained with scikit-learn [36] on binary vectors indicating the presence of each code in the observation window and were fit on the original sequences without data augmentation. LR was trained in three versions, with default regularization, with the inverse regularization strength chosen from 0.01, 0.1, and 1 by validation AUROC, and with this tuned regularization and standardized age, sex, and BMI appended to the code vector. A BiGRU with the same configuration as the BiPETE classifier head was trained on token embeddings without the transformer encoder and without visit or days-ago embeddings, as a deep learning baseline for sequential data.

To assess the contribution of each component, we trained variants of the code-only BiPETE in which one component was changed while all other settings were kept fixed. The variant without RoPE retains only the visit embeddings (SPE only), and the variant without visit embeddings retains only the days-ago embeddings (RoPE only). We also trained a six-block version to assess the effect of encoder depth.

We performed six sensitivity analyses (Table 4). First, to measure the effect of the calendar-time difference, we trained BiPETE and the baselines on an earlier unmatched cohort with a 30-day gap, in which controls were indexed to 30 days before their last recorded encounter (42,942 patients). Second, to measure the effect of the prediction horizon, we built a matched cohort with a 30-day gap, the same ICD-9-CM exclusion, random control selection, and no procedure tokens (21,918 patients), and trained BiPETE on it with and without age, sex, BMI, and race. Third, to separate the effect of the ICD-9-CM exclusion, we repeated the matching without the exclusion at both horizons (32,150 patients at 30 days and 27,738 patients at 15 days). Fourth, to measure the contribution of procedures, we trained BiPETE on the 15-day cohort without the exclusion with and without procedure tokens. Fifth, in the 30-day matched cohort we trained BiPETE with visit indices assigned in reverse order, so that index 1 marks the most recent visit, and with data augmentation, to test whether these training choices change performance. For augmentation, two copies of a random 20% of the training patients, either cases only or both classes, were added with codes randomly dropped, inserted, and shuffled; the main runs used no augmentation. Sixth, on the final cohort, we trained BiPETE with BMI measured before the index date and with the smoking and alcohol indicators added.

To describe the association of patient characteristics with case status, we fit a multivariable logistic regression on the full cohort with age group (younger than 45, 45 to 64, and 65 years or older), sex, BMI per 5 kg/m² measured before the index date, smoking status, and alcohol use, and report odds ratios with 95% confidence intervals. To check the stability of the estimates, we also fit logistic and linear regression models with age, sex, and BMI on each training fold and report the mean and standard deviation of the coefficients across folds. Because the cohort is matched on calendar time and is near-balanced, these estimates describe differences between cases and matched controls and do not estimate absolute risk.

### 2.7 Attribution analysis

To interpret the contribution of EHR codes to tendinopathy prediction, we computed token-level attributions with Integrated Gradients (IG) [19] for the code-only BiPETE, whose performance matched that of the main model (Table 2). IG attributes a prediction to input features by integrating the gradient of the model output along a straight-line path from an uninformative baseline input x′ to the actual input x. In practice, the integral is approximated with m interpolation steps, and the attribution of token i is:

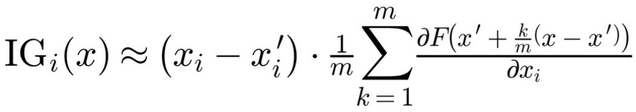

**Table 2.**
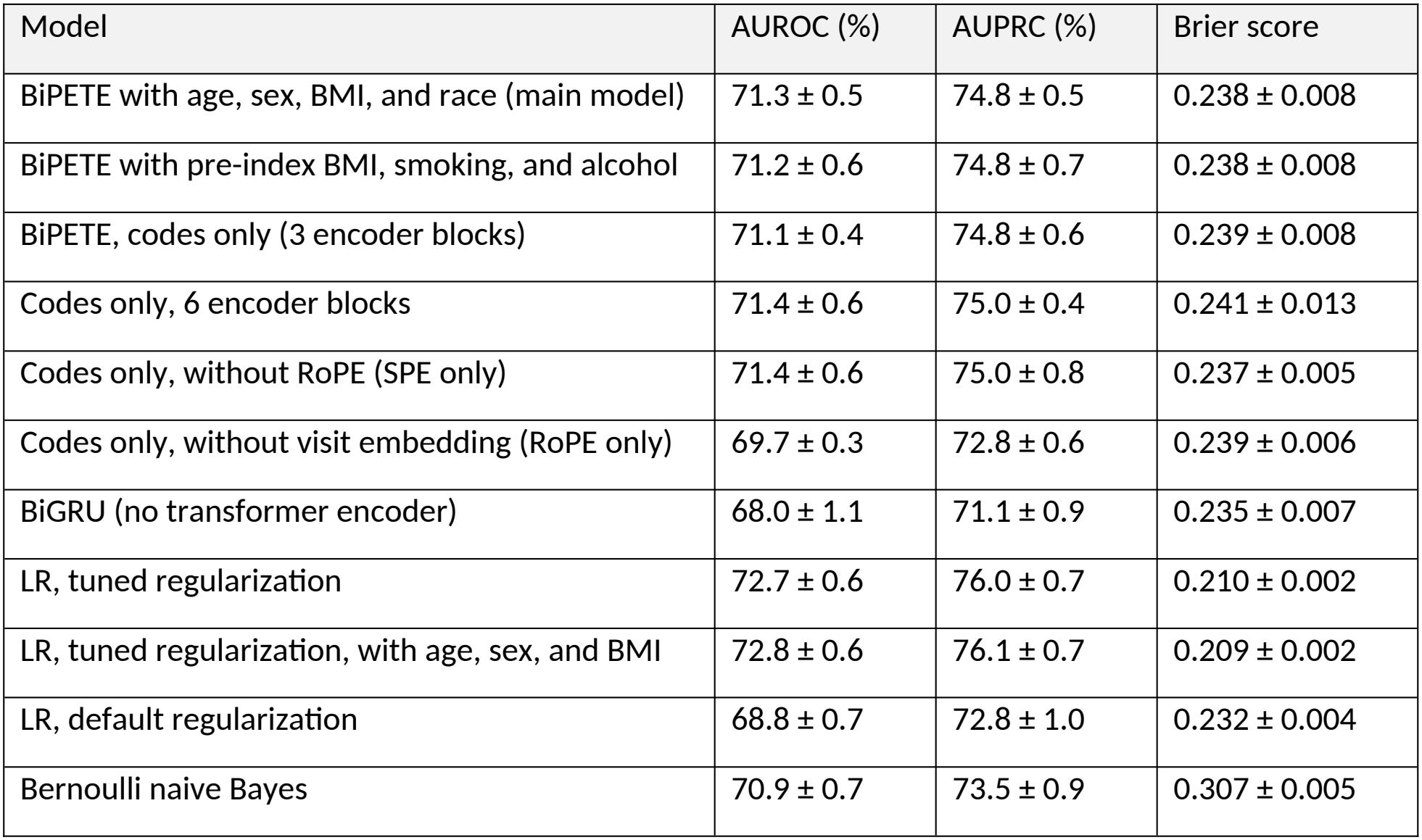
AUROC, AUPRC, and Brier score for tendinopathy prediction in the final cohort (18,688 patients), mean ± SD over five folds. The ablation variants use the code-only BiPETE.

where F is the output logit for tendinopathy and k indexes the interpolation steps. The baseline input was a sequence of padding tokens of the same length, and the visit and days-ago embeddings of the original input were retained, so that the input and the baseline differed only in the codes and the attributions reflect the codes themselves and not their positions. We used m = 50 steps with the LayerIntegratedGradients implementation of Captum [38], applied to the token embedding layer, and summed the attributions over the embedding dimensions of each token. For each instance, we checked that the sum of the token attributions approximated the difference between the model outputs for the input and the baseline, as required by the completeness axiom [19] (median absolute difference below 0.0001 in each of the five folds). A positive attribution increases and a negative attribution decreases the predicted likelihood of tendinopathy.

To summarize attributions across patients, we used only correctly predicted instances [17]. Within each patient, the attributions were normalized to unit L2 norm, as in the original implementation, and the attributions of a token that occurred more than once were averaged. For each token, we computed its mean signed attribution in correctly predicted cases (true positives, TP) and in correctly predicted controls (true negatives, TN), and the pooled mean across both groups, weighted by the number of patients carrying the token. The attributions explain the single output logit for tendinopathy relative to the padding baseline, so a positive mean attribution indicates that a token moved predictions toward tendinopathy and a negative mean attribution indicates that it moved predictions toward non-tendinopathy. We classified tokens by the sign of the pooled mean and ranked them by its magnitude (the 20 codes with the largest pooled mean in each direction are given in Supplementary Table 6), considering only tokens present in at least 100 correctly predicted patients. All values were computed from the attributions on the five held-out test sets.

The original BiPETE study additionally filtered tokens by the ratio of their mean attributions in the two groups [17]; we ranked all tokens by the pooled mean so that they could be compared on a single scale. To check whether the pooled mean reflected the behavior of the model, we selected the tokens whose mean attributions in correctly predicted cases and controls had the same sign, replaced each of them with the padding token in up to 200 correctly predicted test patients carrying it, reran the model of the corresponding fold, and recorded the mean change in predicted probability, so that a positive change indicates that the token raised predicted risk. We considered a masking effect clear when its mean exceeded twice its standard error. As a check that does not depend on the model, we also computed the log odds ratio of carrying each token in cases relative to controls across all test patients.

### 2.8 All of Us cohort

To examine the pipeline in a second data source, we applied it to EHR data from patients with obesity in the All of Us Research Program [23], a national cohort that links electronic health records from health care organizations across the United States. The cohort was constructed as described in Section 2.1. Patients with an ICD-9-CM code that maps to M75–M77 were excluded (39,528 patients), and controls were selected by risk-set matching, so that each control shared the index date of its matched case and calendar-time differences between cases and controls were removed by design. The final All of Us cohort included 58,231 patients, of whom 33,594 (57.7%) were cases (Table 1). Input construction, the BiPETE configuration, and five-fold cross-validation followed Sections 2.2–2.5.

## 3 Results

### 3.1 Cohort characteristics

Of the 100,000 patients in the extract, 19,797 were excluded for prior ICD-9-CM tendinopathy codes (Section 2.1). After matching and applying the two-visit requirement, the final cohort included 18,688 patients, of whom 10,355 (55.4%) were cases (Table 1). The median age was 63 years (interquartile range [IQR] 52–72), 60.1% of patients were female, 87.8% were White and 11.4% Black, and the median BMI was 34.6 kg/m². Before the index date, 10.2% of cases and 11.3% of controls were current smokers, 38.5% of cases and 38.4% of controls were former smokers, and an alcohol history was documented for 32.2% of cases and 28.1% of controls. Patients had a median of 10 visits (IQR 6–18) and 70 tokens (IQR 41–127) in the observation window, with more visits and tokens in cases than in controls (12 vs. 9 visits and 77 vs. 62 tokens). Index years were distributed almost identically in cases and controls (median 2018 in both groups), and the year-only AUROC was 0.497. The vocabulary contained 3,619 tokens, consisting of 1,834 diagnosis categories, 456 procedures, 1,067 medications, 261 abnormal laboratory results, and the ER token.

### 3.2 BiPETE and a tuned logistic regression predicted tendinopathy with similar discrimination

BiPETE with age, sex, BMI, and race achieved an AUROC of 71.3% and an AUPRC of 74.8% (Table 2). The code-only BiPETE performed almost identically (AUROC 71.1%, AUPRC 74.8%), and the patient-level inputs added 0.2 percentage points to the AUROC. Using BMI measured before the index date and adding smoking and alcohol status also left performance essentially unchanged (AUROC 71.2% ± 0.6%, AUPRC 74.8% ± 0.7%). Bernoulli naive Bayes reached an AUROC of 70.9%, and LR with default regularization reached 68.8%. LR with regularization tuned on the validation set reached an AUROC of 72.7%, 1.4 percentage points higher than BiPETE, and adding age, sex, and BMI to the tuned LR raised its AUROC by 0.1 points. The tuned LR also had a higher AUPRC than BiPETE (76.0% vs. 74.8%) and a lower Brier score (0.210 vs. 0.238), which indicates more accurate predicted probabilities. Predicted probabilities clustered near 0.5, so threshold-based metrics varied across folds; at a threshold of 0.5, BiPETE had a sensitivity of 77.0% ± 7.6%, a specificity of 50.7% ± 10.4%, and a PPV of 66.3% ± 2.7% (Supplementary Table 3).

### 3.3 Self-attention and the visit embedding contributed to performance, whereas RoPE did not

Removing the transformer encoder, which leaves the BiGRU on token embeddings, lowered the AUROC of the code-only BiPETE from 71.1% to 68.0%, and removing the visit embedding lowered it to 69.7% (Table 2 and Figure 2). Removing RoPE (71.4%) and increasing the encoder depth to six blocks (71.4%) did not change performance beyond the variation across folds. The same pattern appeared in the 30-day matched cohort, where removing the transformer encoder lowered the AUROC by 3.3 percentage points, removing the visit embedding lowered it by 1.2 points, and removing RoPE had no effect (Supplementary Table 4). In that cohort, reversing the visit order and adding data augmentation also left the AUROC unchanged (67.4% with reversed visit order and 67.5% with augmentation of cases only or of both classes, compared with 67.4%).

**Figure 2.**
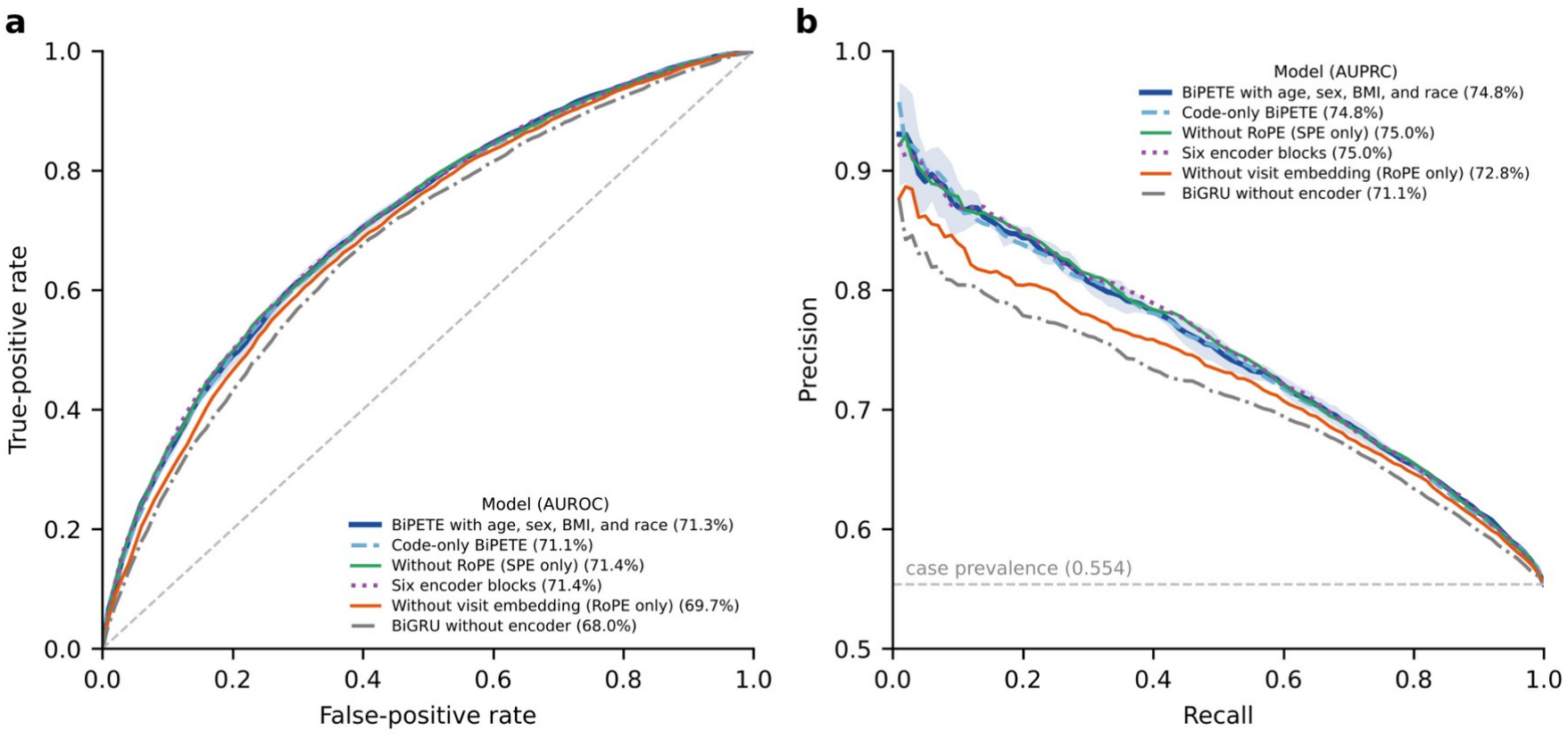
Test receiver operating characteristic (ROC) and precision-recall curves of BiPETE and its ablation variants in the final cohort. (a) ROC curves. (b) Precision-recall curves; the dashed line marks the case prevalence of 0.554, the precision of a random classifier. Curves are averaged over the five held-out test folds after interpolation to a common grid, and the shaded band shows ±1 standard deviation for the main model. Values in parentheses are the mean AUROC or AUPRC across folds (Table 2). The ablation variants are built from the code-only BiPETE.

### 3.4 Case status was associated with middle age and female sex but not with BMI

In the multivariable model on the full cohort (Table 3), the odds of being a case were higher at 45 to 64 years (odds ratio [OR] 1.52, 95% confidence interval [CI] 1.39–1.66) and at 65 years or older (OR 1.25, 95% CI 1.14–1.37) than below 45 years, and lower in men (OR 0.66, 95% CI 0.62–0.70). Continuous age showed no association (OR 1.005 per 10 years), consistent with a nonlinear effect of age. BMI was not associated with case status (OR 0.98 per 5 kg/m², 95% CI 0.96–1.00). Former smoking showed no association (OR 1.01), whereas current smoking was associated with slightly lower odds (OR 0.87, 95% CI 0.79–0.96). Alcohol use of 1 to 7 and more than 7 drinks per week was associated with higher odds than no alcohol use (OR 1.13 and 1.25), and patients without a recorded alcohol history had lower odds (OR 0.88).

**Table 3.** Associations of patient characteristics with case status in a multivariable logistic regression on the final cohort (18,688 patients; 10,355 cases). BMI was measured before the index date.

| Variable | Odds ratio (95% CI) | P |
|---|---|---|
| Age 45–64 years (vs. < 45) | 1.52 (1.39–1.66) | < 0.001 |
| Age ≥ 65 years (vs. < 45) | 1.25 (1.14–1.37) | < 0.001 |
| Male sex (vs. female) | 0.66 (0.62–0.70) | < 0.001 |
| BMI, per 5 kg/m<sup>2</sup> | 0.98 (0.96–1.00) | 0.074 |
| Former smoker (vs. never) | 1.01 (0.95–1.08) | 0.660 |
| Current smoker (vs. never) | 0.87 (0.79–0.96) | 0.007 |
| Alcohol 1–7 drinks per week (vs. none) | 1.13 (1.01–1.27) | 0.027 |
| Alcohol > 7 drinks per week (vs. none) | 1.25 (1.02–1.53) | 0.032 |
| Alcohol not recorded (vs. none) | 0.88 (0.80–0.96) | 0.003 |

Age, sex, and BMI alone separated cases from controls weakly (AUROC 56.6% with grouped age), and adding smoking and alcohol raised this to 57.3%, whereas neither set of variables changed the AUROC of the tuned LR once codes were included (72.8%). The fold-wise estimates from the age, sex, and BMI models agreed with the values in Table 3, with standard deviations of 0.05 or less, and the linear models gave the same directions, with a probability of being a case that was 10.1 and 5.5 percentage points higher for patients aged 45 to 64 years and 65 years or older than for those younger than 45 years, and 9.9 percentage points lower for men.

### 3.5 Matching on the index date removed a calendar-time difference that inflated performance

In the unmatched cohort, in which controls were indexed to their last recorded encounter, the median index year was 2017 for cases and 2021 for controls, and 25.7% of cases compared with 5.1% of controls had ICD-9-CM codes in their observation window. Ranking patients by index year alone gave an AUROC of 0.125, which corresponds to 0.875 when earlier years are scored as higher risk and exceeds the AUROC of every model trained on that cohort (Table 4 and Supplementary Table 5). In that design, Integrated Gradients ranked ICD-9-CM categories among the most influential diagnosis tokens; essential hypertension coded as 401.9, for example, appeared in 17.5% of correctly predicted cases and 2.7% of correctly predicted controls. In the 30-day matched cohort, the median index year was 2018 in both groups, and the year-only AUROC was 0.496.

At a 30-day gap, the AUROC of BiPETE decreased from 83.3% in the unmatched cohort to 68.5% after matching and to 67.4% after the ICD-9-CM exclusion, and LR with default regularization followed the same pattern (82.3%, 67.1%, and 64.9%). The ICD-9-CM exclusion lowered the AUROC of BiPETE by 1.1 percentage points at 30 days and by 0.7 points at 15 days. Shortening the gap from 30 to 15 days raised the AUROC of BiPETE with age, sex, BMI, and race from 67.8% to 71.3% in the cohorts with the exclusion, and LR with default regularization rose by a similar amount (64.9% to 68.8%), although the 15-day cohorts also included procedure tokens. Procedure tokens added 0.5 percentage points (71.5% to 72.0% at 15 days without the exclusion). The procedures most enriched in cases shortly before the index date included shoulder radiographs, joint injections, and physical therapy; in the last 30 days of the observation window of the 15-day cohort without the exclusion, shoulder radiographs were recorded for 4.5% of cases and 0.4% of controls, large-joint injections for 4.3% and 1.6%, and therapeutic exercise for 4.6% and 1.5%.

### 3.6 Earlier musculoskeletal conditions were the strongest indicators of higher predicted risk

Integrated Gradients attributions on the code-only BiPETE identified earlier musculoskeletal conditions as the strongest indicators of higher predicted risk (Table 5 and Supplementary Table 6). These included joint pain and other joint disorders (M25), soft-tissue disorders such as myalgia and limb pain (M79), osteoarthritis (M19), systemic involvement of connective tissue, including polymyalgia rheumatica (M35), other spondylopathies, including spinal stenosis (M48), soft-tissue disorders related to use and pressure, including bursitis (M70), tenosynovitis (M65), ankle sprain (S93), and the presence of functional implants such as joint replacements (Z96). A second group reflected musculoskeletal work-up and treatment, including shoulder and foot radiographs (CPT 73030 and 73630), large-joint injection (CPT 20610), and ibuprofen. Codes for cancer screening and breast tomosynthesis, quality measures for older adults such as fall-risk screening, and general outpatient care also contributed toward cases. Indicators of lower predicted risk (Table 6) included serious chronic illness, such as heart failure, atrial fibrillation, chronic obstructive pulmonary disease, cirrhosis, hypertensive kidney disease, transplanted organ status, cardiac and vascular implants and grafts, and long-term drug therapy, together with abnormal kidney and hematologic laboratory results, pregnancy-related codes and preventive visits for young adults, and body mass index codes (Z68).

**Table 4.** Cohort design and sensitivity analyses, mean ± SD over five folds. LR uses default regularization. Codes include procedures only in the 15-day cohorts. Matched 30-day cohorts used random control selection, and matched 15-day cohorts used the first eligible control in file order.

| Cohort | Gap (days) | ICD-9-CM exclusion | Inputs | Patients (cases) | BiPETE AUROC (%) | LR AUROC (%) | Year-only AUROC |
|---|---|---|---|---|---|---|---|
| Unmatched | 30 | No | Codes | 42,942 (21,475) | 83.3 ± 0.2 | 82.3 ± 0.2 | 0.125 |
| Matched | 30 | No | Codes | 32,150 (16,756) | 68.5 ± 0.8 | 67.1 ± 0.8 | 0.496 |
| Matched | 30 | Yes | Codes | 21,918 (11,421) | 67.4 ± 0.4 | 64.9 ± 0.1 | 0.496 |
| Matched | 30 | Yes | Codes, age, sex, BMI, race | 21,918 (11,421) | 67.8 ± 0.7 | — | 0.496 |
| Matched | 15 | No | Codes without procedures, age, sex, BMI, race | 27,738 (15,340) | 71.5 ± 0.9 | — | 0.496 |
| Matched | 15 | No | Codes, age, sex, BMI, race | 27,738 (15,340) | 72.0 ± 1.1 | 70.0 ± 0.6 | 0.496 |
| Matched (final) | 15 | Yes | Codes, age, sex, BMI, race | 18,688 (10,355) | 71.3 ± 0.5 | 68.8 ± 0.7 | 0.497 |

**Table 5.**
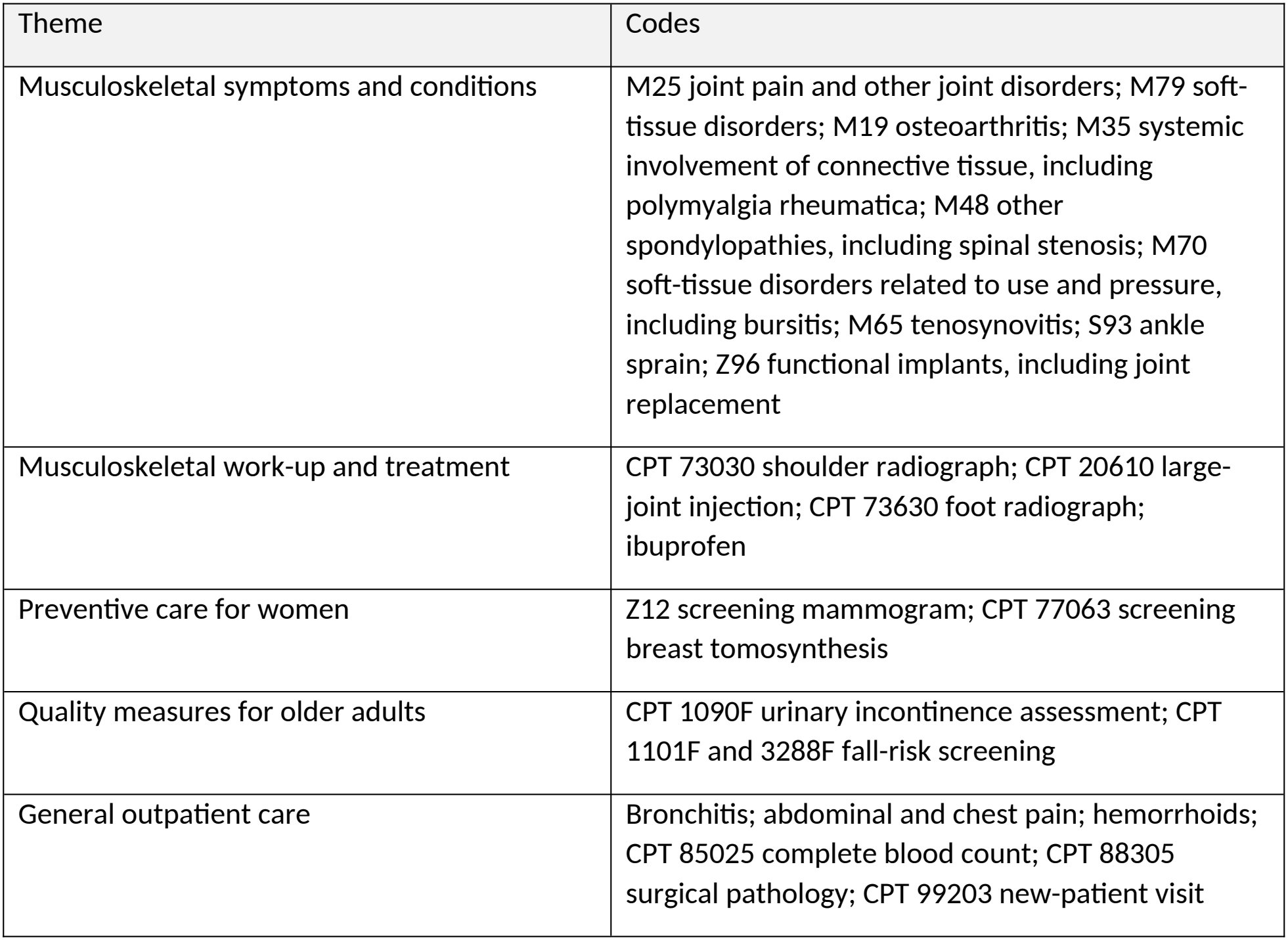
Codes associated with higher predicted tendinopathy risk, grouped by theme. Codes were ranked by their pooled mean signed attribution among correctly predicted patients (Section 2.7); all codes listed have a positive mean and were present in at least 100 of these patients, and signed values for the top codes are given in Supplementary Table 6. Diagnosis codes in Tables 5 and 6 are three-character categories, so each name refers to the whole category.

| Theme | Codes |
|---|---|
| Musculoskeletal symptoms and conditions | M25 joint pain and other joint disorders; M79 soft-tissue disorders; M19 osteoarthritis; M35 systemic involvement of connective tissue, including polymyalgia rheumatica; M48 other spondylopathies, including spinal stenosis; M70 soft-tissue disorders related to use and pressure, including bursitis; M65 tenosynovitis; S93 ankle sprain; Z96 functional implants, including joint replacement |
| Musculoskeletal work-up and treatment | CPT 73030 shoulder radiograph; CPT 20610 large-joint injection; CPT 73630 foot radiograph; ibuprofen |
| Preventive care for women | Z12 screening mammogram; CPT 77063 screening breast tomosynthesis |
| Quality measures for older adults | CPT 1090F urinary incontinence assessment; CPT 1101F and 3288F fall-risk screening |
| General outpatient care | Bronchitis; abdominal and chest pain; hemorrhoids; CPT 85025 complete blood count; CPT 88305 surgical pathology; CPT 99203 new-patient visit |

**Table 6.** Codes associated with lower predicted tendinopathy risk, grouped by theme. Codes were ranked by their pooled mean signed attribution among correctly predicted patients (Section 2.7); all codes listed have a negative mean and were present in at least 100 of these patients.

| Theme | Codes |
|---|---|
| Serious chronic illness | Heart failure; atrial fibrillation; chronic obstructive pulmonary disease; cirrhosis; hypertensive kidney disease; transplanted organ status; cardiac and vascular implants and grafts; long-term drug therapy |
| Abnormal kidney and hematologic laboratory results | Creatinine; urea nitrogen; hemoglobin; hematocrit; red blood cell count; albumin/globulin ratio; white blood cells in urine |
| Pregnancy and preventive care for young adults | Supervision of pregnancy; weeks of gestation; CPT 81025 urine pregnancy test; CPT 99395 preventive visit, ages 18–39 |
| Body mass index documentation | Z68 body mass index codes; CPT 3008F BMI documented |
| Other | CPT 1036F current non-smoker; CPT 99220 hospital observation care |

Of the tokens present in at least 100 correctly predicted patients, 606 had mean attributions of the same sign in correctly predicted cases and controls. When each of these tokens was replaced with the padding token, the direction of the mean change in predicted probability agreed with the sign of the pooled mean for 85.8% of tokens and for 97.2% of the 355 tokens with a clear masking effect. Across the 606 tokens, the pooled mean was correlated with the mean change in predicted probability (Spearman ρ = 0.85), and its sign matched the direction of the log odds ratio for 85.5% of tokens. For example, masking other joint disorders, which include joint pain (M25), lowered the predicted probability by 0.17 on average.

### 3.7 BiPETE reached higher discrimination in the All of Us cohort

Compared with the UPMC cohort, the All of Us cohort was younger (median age 58 vs. 63 years), included more women (64.7% vs. 60.1%) and fewer White patients (58.4% vs. 87.8%), and had a lower median BMI (31.1 vs. 34.6 kg/m²) (Table 1). Its records contained fewer tokens per patient (median 46 vs. 70), fewer patients with at least one medication token (73.8% vs. 97.1%), and a different mix of tokens, with procedures accounting for 3.7% of tokens compared with 24.1% and no emergency visit tokens. Cases made up 57.7% of the All of Us cohort, so the AUPRC of a random classifier is approximately 0.58. Across the five folds, BiPETE with age, sex, BMI, and race achieved a test AUROC of 77.1% ± 0.1% and an AUPRC of 81.2% ± 0.1% in the All of Us cohort, compared with 71.3% and 74.8% for the same model in the UPMC cohort (Table 2).

## 4 Discussion

### 4.1 Code presence may carry most of the predictive information

In this study, we applied BiPETE, a transformer encoder classifier with relative (RoPE) and absolute (SPE) visit-level positional encodings, to predict first recorded tendinopathy in patients with obesity from UPMC EHR data, using a risk-set matched case-control design in which each control shares the index date of its case. Without large-scale pretraining, BiPETE achieved an AUROC of 71.3% and an AUPRC of 74.8%. Within the model, self-attention over the code sequence and the visit embedding appeared to account for most of the performance, since removing the transformer encoder lowered the AUROC by 3.1 percentage points and removing the visit embedding lowered it by 1.4 points. A logistic regression with tuned regularization reached a higher AUROC (72.7%) and AUPRC (76.0%) with more accurate predicted probabilities (Brier score 0.210 compared with 0.238), and naive Bayes performed close to BiPETE (70.9%), which suggests that the presence of individual codes may carry most of the predictive information in this cohort, with a smaller contribution from their order and timing.

Prediction performance was lower than the AUROC of approximately 96% reported for ASUD [17], which may reflect differences in the outcome and the study design. Tendinopathy develops gradually and is often managed in outpatient or non-physician settings such as physical therapy, so its precursors may be recorded less completely in the EHR than those of substance use disorders. Our matched design also removed the calendar-time differences between cases and controls that inflated the performance of every model in our earlier unmatched cohort. The AUPRC values of the two studies are not directly comparable, because the AUPRC of a random classifier is approximately 0.55 in our cohort and approximately 0.2 to 0.25 in the original cohorts.

The two positional encodings contributed differently in our cohort than in the original study. In our cohort, the visit embedding improved performance at both the 15-day and 30-day horizons and RoPE did not, whereas in the original study the model with RoPE alone came closest to the full model, and the model with SPE alone reached an AUROC of 88.3%, compared with 96.5% for the full model [17].

Patients in our cohorts had a one-year observation window with a median of 10 visits in the final cohort, so the order of visits may carry most of the temporal information that the exact number of days between them provides, and RoPE may contribute more with longer histories in which visit gaps vary over a wider range. Reversing the visit order did not change performance, which may reflect that both the self-attention layers and the bidirectional GRU read the visit sequence in both directions. A deeper encoder did not improve performance, consistent with the moderate size of the cohort relative to the number of model parameters.

### 4.2 Calendar time and the prediction horizon shape apparent performance

Our analysis also suggests how the choice of control index date affects EHR-based case-control studies. In a preliminary design that followed an existing preprocessing pipeline, cases were indexed to their first diagnosis and controls to their last recorded encounter. Because most control records ended in 2021, control observation windows clustered in that year, whereas case windows were spread from 2015 to 2021, and the index year alone separated the two groups with an AUROC of 0.875. Codes that mark the calendar period in which records were created, such as ICD-9-CM categories, then became some of the most influential predictors in Integrated Gradients attributions, and both BiPETE and logistic regression exceeded an AUROC of 82%. Risk-set matching [27] removed this difference, reducing the year-only AUROC to 0.496 and the AUROC of BiPETE to 68.5% in the same 30-day setting, which is consistent with the temporal bias described for case-control designs [20]. These findings suggest that attribution analysis and simple checks such as the year-only AUROC could help detect problems in cohort construction, in addition to their role in clinical interpretation.

The prediction horizon had a larger effect on performance than any model component. Shortening the gap between the index date and the diagnosis from 30 to 15 days raised the AUROC of BiPETE by 3.5 percentage points, of which about 0.5 points came from the procedure tokens added in the 15-day cohorts, and the baselines improved by similar amounts, so the shorter horizon makes the prediction task easier for all models. Part of this gain likely reflects the diagnostic work-up already in progress, since shoulder radiographs, joint injections, and physical therapy were enriched in cases shortly before the index date. A 15-day horizon therefore identifies patients early in an evaluation for tendon symptoms, whereas primary prevention would require longer horizons, at the cost of lower discrimination.

### 4.3 Patient characteristics and attributed codes

Among the patient characteristics, the odds of being a case were highest at 45 to 64 years and lower in men, and BMI showed no association. The nonlinear age pattern appeared only when age was grouped, so a single linear age term would have missed it. The absence of a BMI association does not indicate that BMI is unrelated to tendinopathy, because all patients had a BMI of at least 27 kg/m², which narrows the range over which an association could be detected. Because the cohort is matched on calendar time and is near-balanced, these estimates describe differences between cases and matched controls and should not be read as absolute risks.

Former smoking showed no association and current smoking slightly lower odds. A meta-analysis of rotator cuff disease also found no difference between former or current smokers and never smokers [39], although smoking has been associated with rotator cuff tears in a clinical cohort [40]. The lower odds among current smokers in our cohort may reflect confounding by other illness or less frequent musculoskeletal care among smokers. Alcohol use showed higher odds with more drinks per week, but alcohol was recorded for only about 30% of patients, and the lower odds among patients without a record may mainly reflect differences in documentation. Neither smoking and alcohol nor age, sex, and BMI improved discrimination once the code sequences were included, which suggests that their information may largely be captured by the diagnoses, procedures, and medications in the record.

The Integrated Gradients attributions point to earlier musculoskeletal conditions, such as joint and soft-tissue pain, osteoarthritis, and bursitis, as the strongest indicators of higher predicted risk. Shoulder radiographs and joint injections also pushed predictions toward cases, which likely reflects the diagnostic work-up included in the 15-day horizon (Section 3.5). Preventive care codes for women and quality measures for older adults pushed predictions toward cases, consistent with the higher odds in women and in middle and older age. Serious chronic illness, abnormal kidney and hematologic laboratory results, and pregnancy-related care pushed predictions toward controls. These associations should not be read as protective effects, because tendinopathy may be diagnosed less often in patients whose care focuses on major chronic disease or pregnancy, or who are less physically active, and confounding by indication may affect treatment codes. Body mass index codes (Z68) also pushed predictions toward controls, consistent with the absence of a BMI association in the multivariable analysis.

### 4.4 Comparison with the All of Us cohort

BiPETE reached a higher AUROC in the All of Us cohort than in the UPMC cohort (77.1% vs. 71.3%). Controls in both cohorts were matched to cases on the index date, so calendar-time differences are unlikely to explain this gap. One possible explanation is that the All of Us cohort included about three times as many patients (58,231 vs. 18,688), and a transformer with approximately 35.5 million parameters may benefit more from additional training data than a linear model does. This could also explain why BiPETE did not outperform a tuned logistic regression in the smaller UPMC cohort, and it is consistent with the absence of a gain from a deeper encoder in that cohort (Section 3.3). Other differences between the cohorts may also contribute, since the All of Us cohort was younger, more racially diverse, and had a lower median BMI, and its records contained fewer tokens per patient, fewer medication records, and a smaller share of procedure tokens (3.7% vs. 24.1%). Case prevalence was slightly higher (57.7% vs. 55.4%), which raises the AUPRC expected by chance but does not affect the AUROC. Logistic regression and the other baselines were not trained in the All of Us cohort, so these results do not show whether BiPETE outperforms simpler models when more data are available. Training the same baselines in both cohorts, or training BiPETE on a subsample of the All of Us cohort of the same size as the UPMC cohort, would test this explanation.

### 4.5 Limitations

All data in the main analysis came from a single health system, and the All of Us analysis covered only the main BiPETE model, so the generalizability of the model to other institutions remains to be established.

The near-balanced matched design increases PPV and AUPRC relative to the real-world prevalence of tendinopathy in patients with obesity, so threshold-based metrics do not represent performance in clinical deployment. The exclusion of patients with ICD-9-CM tendinopathy codes removed 19,797 patients, the two-visit requirement left some members of matched pairs unpaired, and controls in the final cohort were selected in file order, so the final cohort may differ from the full population of patients with obesity.

The hyperparameters of BiPETE were not tuned, so its performance may be underestimated. The regularization of logistic regression was tuned on the validation set, but the strongest value in the search grid was selected in every fold, so stronger regularization might have improved logistic regression further. BiPETE was trained without pretraining on large EHR corpora, which may improve performance [14, 15], and its BiGRU head uses only the first of its two recurrent layers, as in the original implementation, which we did not modify.

The 15-day horizon includes part of the diagnostic work-up, so the reported performance applies to patients already under evaluation for tendon symptoms. Tendinopathy is likely under-coded in the EHR, diagnosis codes were truncated to three-character categories, and patients whose only tendon-related code was M66 were retained as controls, which may introduce label noise.

BMI in the main model was taken from the measurement closest to the index date, which for about half of the patients differed from the latest measurement before it, although replacing it changed BMI by a median of 0.76 kg/m² and did not change performance. Smoking and alcohol status came from routine documentation, and alcohol use was recorded for only about 30% of patients.

Attributions from transformer models depend on context, so the same code can receive different attributions across patients, and confounding by indication may cause treatment codes associated with more severe disease to appear as risk factors. The masking analysis measures how the model responds to each code and does not establish clinical risk, and both the attributions and the masking effects depend on the choice of the padding token as the baseline.

### 4.6 Conclusions

In conclusion, we applied BiPETE to predict first recorded tendinopathy in patients with obesity using a risk-set matched case-control design and achieved an AUROC of 71.3% without large-scale pretraining. Self-attention over the code sequence and the visit embedding contributed to performance, whereas the rotary encoding of days between visits did not, and a tuned logistic regression performed slightly better, which suggests that code presence may carry most of the available signal for this outcome. The comparison of matched and unmatched designs suggests that aligning the calendar time of case and control observation windows is needed to prevent models from learning the period in which records were created. The sign of the mean attribution agreed with the effect of removing each code from patient records for 86% of the codes tested, which supports the use of signed attribution summaries for interpreting EHR models. In the All of Us cohort, BiPETE reached an AUROC of 77.1%, although that analysis did not include the baselines and sensitivity analyses of the UPMC cohort. Future work will include external validation with the same design in both data sources, longer prediction horizons for primary prevention, hyperparameter tuning, and pretraining on larger EHR corpora.

## Acknowledgments

This research was supported in part by the University of Pittsburgh Center for Research Computing, RRID:SCR_022735, through the resources provided. Specifically, this work used the H2P cluster, which is supported by NSF award number OAC-2117681. The research data were retrieved by R3, which was supported by the National Institutes of Health through Grant Number UL1 TR001857. We gratefully acknowledge All of Us participants for their contributions, without whom this research would not have been possible. We also thank the National Institutes of Health’s All of Us Research Program for making available the participant data and cohorts examined in this study.

## Author contributions

Tianyi Zhang and Jiusi Wang: conceptualization, data curation, formal analysis, software, visualization, writing (original draft). Kevin Wang: data curation, formal analysis, and software for the All of Us cohort. Daniel Lee: software (BiPETE implementation). Ruihan Huang: data curation (cohort preprocessing pipeline). Mingqiang Ren: methodology (conceptualization, tendinopathy outcome definition). LiRong Wang: conceptualization, supervision, writing (review and editing).

## Funding

This research received no specific grant from any funding agency in the public, commercial, or not-for-profit sectors.

## Competing interests

The authors declare no competing interests.

## Ethics approval

This study used de-identified EHR data and was determined not to constitute human subjects research by the University of Pittsburgh Institutional Review Board (STUDY19020153).

## Data availability

The UPMC EHR data used in this study contain protected health information and are not publicly available. Access requires approval by the University of Pittsburgh Institutional Review Board and a data request through the University of Pittsburgh Health Record Research Request (R3) service. All of Us data are available to registered researchers through the All of Us Researcher Workbench (https://www.researchallofus.org).

## Code availability

The original BiPETE implementation is available at https://github.com/iland24/bipete. The code used for this study is available from the corresponding author upon reasonable request.

---

**Supplementary Table 1.** Criteria and codes used to define the cohort.

| Criterion | Definition |
|---|---|
| Obesity (cohort eligibility) | First recorded BMI of at least 27 kg/m<sup>2</sup> in the vital signs table; this date is the eligibility date |
| Tendinopathy (case definition) | ICD-10-CM M75 (shoulder lesions), M76 (enthesopathies of the lower limb, excluding foot), and M77 (other enthesopathies) |
| Not used as a case code | ICD-10-CM M66 (spontaneous rupture of synovium and tendon) |
| Prior ICD-9-CM tendinopathy (exclusion) | 726, 726.0, 726.1, 726.10, 726.11, 726.12, 726.13, 726.19, 726.2, 726.31, 726.32, 726.4, 726.5, 726.62, 726.64, 726.69, 726.7, 726.70, 726.71, 726.72, 726.73, 726.79, 726.8, 726.9, 726.90, 727.61 (26 codes that map to M75–M77 in the crosswalk [26]) |

**Supplementary Table 2.** Characteristics of the matched cohort before the two-visit requirement (24,230 patients; 12,115 cases and 12,115 controls). Values are n (%) unless stated otherwise. Age is computed at the index date. Other races include Asian, American Indian or Alaska Native, and Pacific Islander.

| Characteristic | All | Cases | Controls |
|---|---|---|---|
| Patients | 24,230 | 12,115 | 12,115 |
| Age, median (IQR), years | 62 (51–71) | 62 (52–71) | 62 (49–72) |
| Age < 45 years | 3,980 (16.4) | 1,695 (14.0) | 2,285 (18.9) |
| Age 45–64 years | 9,999 (41.3) | 5,328 (44.0) | 4,671 (38.6) |
| Age ≥ 65 years | 10,251 (42.3) | 5,092 (42.0) | 5,159 (42.6) |
| Female sex | 14,133 (58.3) | 7,534 (62.2) | 6,599 (54.5) |
| Race: White | 21,409 (88.4) | 10,474 (86.5) | 10,935 (90.3) |
| Race: Black | 2,592 (10.7) | 1,488 (12.3) | 1,104 (9.1) |
| Race: other | 126 (0.5) | 77 (0.6) | 49 (0.4) |
| Race: not specified or declined | 103 (0.4) | 76 (0.6) | 27 (0.2) |
| Ethnicity: Hispanic or Latino | 137 (0.6) | 56 (0.5) | 81 (0.7) |
| Ethnicity: not Hispanic or Latino | 23,301 (96.2) | 11,568 (95.5) | 11,733 (96.8) |
| Ethnicity: not specified or declined | 792 (3.3) | 491 (4.1) | 301 (2.5) |
| Index year, median (range) | 2018 (2016–2021) | 2018 (2016–2021) | 2018 (2016–2021) |

**Supplementary Table 3.** Sensitivity, specificity, and PPV for tendinopathy prediction at a decision threshold of 0.5 in the final cohort (18,688 patients). Values are percentages, mean ± SD over five folds.

| Model | Sensitivity (%) | Specificity (%) | PPV (%) |
|---|---|---|---|
| BiPETE with age, sex, BMI, and race (main model) | 77.0 ± 7.6 | 50.7 ± 10.4 | 66.3 ± 2.7 |
| BiPETE with pre-index BMI, smoking, and alcohol | 77.2 ± 7.7 | 50.6 ± 10.6 | 66.3 ± 2.7 |
| BiPETE, codes only | 71.8 ± 7.0 | 57.3 ± 8.3 | 67.9 ± 2.2 |
| BiGRU (no transformer encoder) | 71.3 ± 6.4 | 54.7 ± 6.5 | 66.2 ± 1.4 |
| LR, tuned regularization | 71.8 ± 1.4 | 61.1 ± 0.8 | 69.7 ± 0.3 |
| LR, tuned regularization, with age, sex, and BMI | 71.9 ± 1.4 | 61.2 ± 0.9 | 69.7 ± 0.4 |
| Bernoulli naive Bayes | 58.2 ± 1.1 | 71.4 ± 0.6 | 71.7 ± 0.3 |

**Supplementary Table 4.** Performance in the 30-day matched cohort with the ICD-9-CM exclusion (21,918 patients; 11,421 cases and 10,497 controls; mean ± SD over five folds).

| Model | AUROC (%) | AUPRC (%) | Brier score |
|---|---|---|---|
| BiPETE (3 encoder blocks) | 67.4 ± 0.4 | 67.7 ± 0.5 | 0.250 ± 0.012 |
| BiPETE (6 encoder blocks) | 67.7 ± 0.6 | 68.0 ± 0.8 | 0.237 ± 0.002 |
| Without RoPE (SPE only) | 67.5 ± 0.5 | 67.6 ± 0.4 | 0.248 ± 0.011 |
| Without visit embedding (RoPE only) | 66.2 ± 0.3 | 66.4 ± 0.7 | 0.242 ± 0.007 |
| Reversed visit order | 67.4 ± 0.6 | 67.7 ± 0.4 | 0.255 ± 0.011 |
| BiPETE with age, sex, BMI, and race | 67.8 ± 0.7 | 68.1 ± 0.6 | 0.245 ± 0.010 |
| BiGRU | 64.1 ± 0.9 | 64.3 ± 1.4 | 0.245 ± 0.009 |
| Logistic regression | 64.9 ± 0.1 | 65.9 ± 0.5 | 0.242 ± 0.001 |
| Bernoulli naive Bayes | 66.8 ± 0.5 | 67.1 ± 0.2 | 0.313 ± 0.006 |
| Data augmentation, cases only | 67.5 ± 0.6 | 67.7 ± 0.5 | 0.248 ± 0.009 |
| Data augmentation, both classes | 67.5 ± 0.6 | 67.7 ± 0.5 | 0.249 ± 0.008 |

**Supplementary Table 5.**
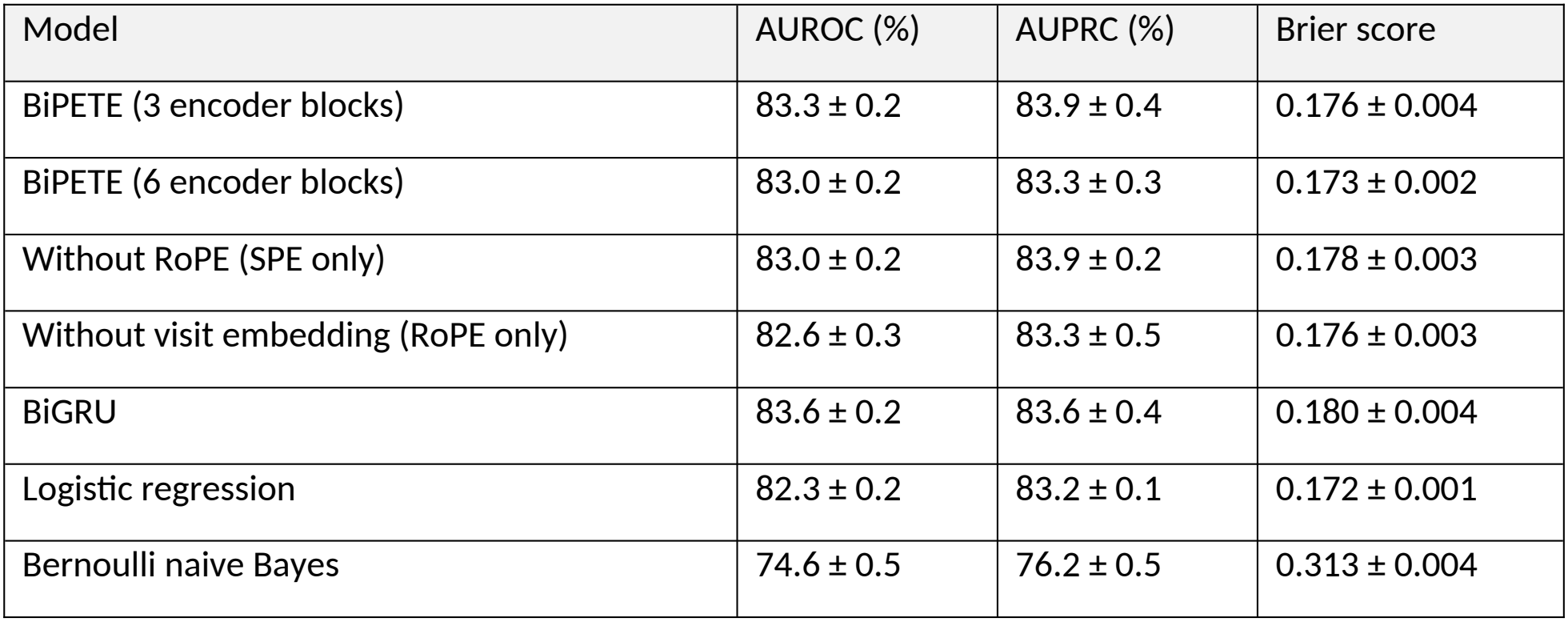
Performance under the earlier unmatched design, in which controls were indexed to their last recorded encounter (42,942 patients; 21,475 cases and 21,467 controls; mean ± SD over five folds).

| Model | AUROC (%) | AUPRC (%) | Brier score |
|---|---|---|---|
| BiPETE (3 encoder blocks) | 83.3 ± 0.2 | 83.9 ± 0.4 | 0.176 ± 0.004 |
| BiPETE (6 encoder blocks) | 83.0 ± 0.2 | 83.3 ± 0.3 | 0.173 ± 0.002 |
| Without RoPE (SPE only) | 83.0 ± 0.2 | 83.9 ± 0.2 | 0.178 ± 0.003 |
| Without visit embedding (RoPE only) | 82.6 ± 0.3 | 83.3 ± 0.5 | 0.176 ± 0.003 |
| BiGRU | 83.6 ± 0.2 | 83.6 ± 0.4 | 0.180 ± 0.004 |
| Logistic regression | 82.3 ± 0.2 | 83.2 ± 0.1 | 0.172 ± 0.001 |
| Bernoulli naive Bayes | 74.6 ± 0.5 | 76.2 ± 0.5 | 0.313 ± 0.004 |

**Supplementary Table 6.** Signed Integrated Gradients attributions of the 20 codes with the largest pooled mean attribution in each direction. Attributions explain the output logit for tendinopathy relative to a padding baseline and are averaged over correctly predicted patients carrying the code in the five held-out test sets. TP, correctly predicted cases; TN, correctly predicted controls. Diagnosis codes are three-character categories.

| Direction | Code | Mean signed attribution, pooled | Mean in TP (n) | Mean in TN (n) |
|---|---|---|---|---|
| Higher risk | M25 Other joint disorders | +0.513 | +0.503 (4,125) | +0.686 (220) |
| Higher risk | M79 Other soft tissue disorders | +0.406 | +0.394 (2,795) | +0.579 (191) |
| Higher risk | CPT 73030 Shoulder radiograph | +0.290 | +0.293 (904) | +0.165 (20) |
| Higher risk | Z12 Screening for malignant neoplasms | +0.285 | +0.216 (4,061) | +0.501 (1,304) |
| Higher risk | CPT 20610 Large-joint injection | +0.281 | +0.284 (1,204) | +0.115 (27) |
| Higher risk | CPT 77063 Screening breast tomosynthesis | +0.225 | +0.220 (1,113) | +0.264 (132) |
| Higher risk | M19 Other osteoarthritis | +0.219 | +0.189 (2,659) | +0.379 (485) |
| Higher risk | CPT 85025 Complete blood count | +0.167 | +0.118 (293) | +0.302 (105) |
| Higher risk | CPT 73630 Foot radiograph | +0.120 | +0.124 (663) | +0.079 (59) |
| Higher risk | M35 Other systemic involvement of connective tissue | +0.111 | +0.108 (188) | +0.146 (14) |
| Higher risk | M48 Other spondylopathies | +0.101 | +0.089 (975) | +0.188 (141) |
| Higher risk | K64 Hemorrhoids | +0.099 | +0.079 (503) | +0.193 (109) |
| Higher risk | CPT 88305 Surgical pathology | +0.089 | +0.069 (1,272) | +0.157 (379) |
| Higher risk | Z96 Presence of other functional implants | +0.089 | +0.058 (1,139) | +0.254 (217) |
| Higher risk | J20 Acute bronchitis | +0.086 | +0.081 (499) | +0.105 (158) |
| Higher risk | D89 Other disorders involving the immune mechanism | +0.084 | +0.013 (67) | +0.155 (68) |
| Higher risk | CPT 99203 New-patient office visit | +0.084 | +0.060 (1,849) | +0.205 (370) |
| Higher risk | CPT 90471 Immunization administration | +0.083 | +0.030 (1,075) | +0.182 (572) |
| Higher risk | S93 Sprain of ankle and foot | +0.079 | +0.078 (229) | +0.100 (21) |
| Higher risk | R10 Abdominal and pelvic pain | +0.078 | +0.060 (1,426) | +0.141 (422) |
| Lower risk | CPT 3008F BMI documented | -0.362 | -0.389 (28) | -0.360 (343) |
| Lower risk | Z34 Supervision of normal pregnancy | -0.137 | -0.040 (25) | -0.159 (107) |
| Lower risk | Abnormal urine white blood cells | -0.107 | -0.084 (445) | -0.140 (306) |
| Lower risk | CPT 81025 Urine pregnancy test | -0.099 | -0.079 (108) | -0.115 (141) |
| Lower risk | Z3A Weeks of gestation | -0.099 | -0.029 (26) | -0.114 (124) |
| Lower risk | CPT 99395 Preventive visit, ages 18–39 | -0.096 | -0.062 (154) | -0.126 (179) |
| Lower risk | CPT 1036F Current non-smoker | -0.085 | -0.048 (269) | -0.117 (309) |
| Lower risk | Z94 Transplanted organ and tissue status | -0.068 | -0.025 (62) | -0.086 (142) |
| Lower risk | Abnormal creatinine | -0.059 | -0.033 (1,025) | -0.090 (898) |
| Lower risk | Z95 Presence of cardiac and vascular implants and grafts | -0.050 | -0.027 (629) | -0.070 (738) |
| Lower risk | I50 Heart failure | -0.039 | -0.024 (483) | -0.053 (551) |
| Lower risk | Abnormal hemoglobin | -0.038 | -0.026 (1,661) | -0.056 (1,106) |
| Lower risk | G35 Multiple sclerosis | -0.036 | -0.022 (56) | -0.053 (49) |
| Lower risk | Abnormal urea nitrogen | -0.033 | -0.019 (1,179) | -0.051 (957) |
| Lower risk | I48 Atrial fibrillation and flutter | -0.030 | -0.021 (581) | -0.036 (727) |
| Lower risk | K74 Fibrosis and cirrhosis of liver | -0.025 | -0.020 (111) | -0.031 (102) |
| Lower risk | J44 Other chronic obstructive pulmonary disease | -0.024 | -0.019 (706) | -0.031 (489) |
| Lower risk | CPT 99244 Office consultation | -0.024 | -0.028 (496) | -0.011 (153) |
| Lower risk | Abnormal albumin/globulin ratio | -0.022 | -0.014 (397) | -0.032 (333) |
| Lower risk | Z79 Long-term (current) drug therapy | -0.021 | -0.017 (3,224) | -0.027 (1,856) |

## Notes

### Competing Interest Statement

The authors have declared no competing interest.

## References

[1] Millar, N. L., et al., Tendinopathy, Nature Reviews Disease Primers 7, 1, (2021).

[2] Albers, I. S., Zwerver, J., Diercks, R. L., Dekker, J. H. & Van den Akker-Scheek, I., Incidence and prevalence of lower extremity tendinopathy in a Dutch general practice population: a cross sectional study, BMC Musculoskeletal Disorders 17, 16, (2016).

[3] Hales, C. M., Fryar, C. D., Carroll, M. D., Freedman, D. S. & Ogden, C. L., Trends in obesity and severe obesity prevalence in US youth and adults by sex and age, 2007-2008 to 2015-2016, JAMA 319, 1723–1725, (2018).

[4] Gaida, J. E., Ashe, M. C., Bass, S. L. & Cook, J. L., Is adiposity an under-recognized risk factor for tendinopathy? A systematic review, Arthritis Care & Research 61, 840–849, (2009).

[5] Franceschi, F. et al., Obesity as a risk factor for tendinopathy: a systematic review, International Journal of Endocrinology 2014, 670262, (2014).

[6] Macchi, M., Spezia, M., Elli, S., Schiaffini, G. & Chisari, E., Obesity increases the risk of tendinopathy, tendon tear and rupture, and postoperative complications: a systematic review of clinical studies, Clinical Orthopaedics and Related Research 478, 1839–1847, (2020).

[7] Abate, M. et al., Pathogenesis of tendinopathies: inflammation or degeneration?, Arthritis Research & Therapy 11, 235, (2009).

[8] van der Linden, P. D. et al., Increased risk of Achilles tendon rupture with quinolone antibacterial use, especially in elderly patients taking oral corticosteroids, Archives of Internal Medicine 163, 1801–1807, (2003).

[9] Shickel, B., Tighe, P. J., Bihorac, A. & Rashidi, P., Deep EHR: a survey of recent advances in deep learning techniques for electronic health record (EHR) analysis, IEEE Journal of Biomedical and Health Informatics 22, 1589–1604, (2018).

[10] Rajkomar, A. et al., Scalable and accurate deep learning with electronic health records, NPJ Digital Medicine 1, 18, (2018).

[11] Xie, F. et al., Deep learning for temporal data representation in electronic health records: A systematic review of challenges and methodologies, Journal of Biomedical Informatics 126, 103980, (2022).

[12] Choi, E., et al., RETAIN: An interpretable predictive model for healthcare using reverse time attention mechanism, in Advances in Neural Information Processing Systems 29, 3504–3512, (2016).

13. Vaswani, A., et al., Attention is all you need, in Advances in Neural Information Processing Systems 30, 5998–6008, (2017).

[14] Li, Y. et al., BEHRT: transformer for electronic health records, Scientific Reports 10, 7155, (2020).

[15] Rasmy, L., Xiang, Y., Xie, Z., Tao, C. & Zhi, D., Med-BERT: pretrained contextualized embeddings on large-scale structured electronic health records for disease prediction, NPJ Digital Medicine 4, 86, (2021).

[16] Yang, Z., Mitra, A., Liu, W., Berlowitz, D. & Yu, H., TransformEHR: transformer-based encoder-decoder generative model to enhance prediction of disease outcomes using electronic health records, Nature Communications 14, 7857, (2023).

[17] Lee, D. S., Haedo-Cruz, M. S., Jiang, C., Miranda, O. & Wang, L., BiPETE: A bi-positional embedding transformer encoder for risk assessment of alcohol and substance use disorder with electronic health records, arXiv preprint arXiv:2511.04998, (2025).

[18] Su, J. et al., RoFormer: Enhanced transformer with rotary position embedding, Neurocomputing 568, 127063, (2024).

19. Sundararajan, M., Taly, A. & Yan, Q., Axiomatic attribution for deep networks, in International Conference on Machine Learning (ICML), 3319–3328 (PMLR), (2017).

[20] Yuan, W. et al., Temporal bias in case-control design: preventing reliable predictions of the future, Nature Communications 12, 1107, (2021).

[21] Sadeghi, Z. et al., A review of Explainable Artificial Intelligence in healthcare, Computers and Electrical Engineering 118, 109370, (2024).

[22] Abgrall, G., Holder, A. L., Chelly Dagdia, Z., Zeitouni, K. & Monnet, X., Should AI models be explainable to clinicians?, Critical Care 28, 301, (2024).

23. The All of Us Research Program Investigators, The “All of Us” Research Program, New England Journal of Medicine 381, 668–676, (2019).

[24] Shumski, E. J., Lindow, M. F. & Mauntel, T. C., Tendinopathy prevalence in US military service members, BMJ Military Health, doi:10.1136/military-2025-003031, (2025).

[25] Scott, A., et al., ICON 2019: International Scientific Tendinopathy Symposium Consensus: Clinical Terminology, British Journal of Sports Medicine 54, 260–262, (2020).

[26] Fung, K. W., et al., Preparing for the ICD-10-CM transition: automated methods for translating ICD codes in clinical phenotype definitions, eGEMs (Generating Evidence & Methods to improve patient outcomes) 4, 1211, (2016).

[27] Langholz, B. & Goldstein, L., Risk set sampling in epidemiologic cohort studies, Statistical Science 11, 35–53, (1996).

[28] Knox, C. et al., DrugBank 6.0: the DrugBank Knowledgebase for 2024, Nucleic Acids Research 52, D1265–D1275, (2024).

[29] McDonald, C. J. et al., LOINC, a universal standard for identifying laboratory observations: a 5-year update, Clinical Chemistry 49, 624–633, (2003).

[30] Devlin, J., Chang, M.-W., Lee, K. & Toutanova, K., BERT: Pre-training of deep bidirectional transformers for language understanding, in Proceedings of the 2019 Conference of the North American Chapter of the Association for Computational Linguistics (NAACL-HLT), 4171–4186, (2019).

31. Xiong, R., et al., On layer normalization in the transformer architecture, in International Conference on Machine Learning (ICML), 10524–10533 (PMLR), (2020).

[32] Cho, K. et al., Learning phrase representations using RNN encoder-decoder for statistical machine translation, in Proceedings of the 2014 Conference on Empirical Methods in Natural Language Processing (EMNLP), 1724–1734, (2014).

[33] Graves, A. & Schmidhuber, J., Framewise phoneme classification with bidirectional LSTM and other neural network architectures, Neural Networks 18, 602–610, (2005).

[34] Paszke, A., et al., PyTorch: An imperative style, high-performance deep learning library, in Advances in Neural Information Processing Systems 32, 8024–8035, (2019).

[35] Rodriguez, J. D., Perez, A. & Lozano, J. A., Sensitivity analysis of k-fold cross validation in prediction error estimation, IEEE Transactions on Pattern Analysis and Machine Intelligence 32, 569–575, (2010).

[36] Pedregosa, F. et al., Scikit-learn: Machine learning in Python, Journal of Machine Learning Research 12, 2825–2830, (2011).

[37] Saito, T. & Rehmsmeier, M., The precision-recall plot is more informative than the ROC plot when evaluating binary classifiers on imbalanced datasets, PLoS ONE 10, e0118432, (2015).

[38] Kokhlikyan, N., et al., Captum: A unified and generic model interpretability library for PyTorch, arXiv preprint arXiv:2009.07896, (2020).

[39] Grusky, A. Z., Giri, A., O’Hanlon, D. & Jain, N. B., The relationship of aging and smoking with rotator cuff disease: a systematic review and meta-analysis, American Journal of Physical Medicine & Rehabilitation 101, 331–340, (2022).

[40] Baumgarten, K. M. et al., Cigarette smoking increases the risk for rotator cuff tears, Clinical Orthopaedics and Related Research 468, 1534–1541, (2010).

